# Bindability of intrinsically disordered regions probed by *de novo* binder design

**DOI:** 10.64898/2026.12.07.772011

**Authors:** Wiktoria Sztangierska, Ida K. Grene, Vili Lampinen, Sophia W. You, Justyn R. Hilbig, Magnus Kjaergaard, Joseph M. Rogers

## Abstract

Intrinsically disordered regions (IDRs) are flexible in isolation, but peptide regions may fold upon complex formation with a protein binder. *De novo* protein design can generate binders to target peptides from IDRs, with “sequence-only” design allowing for co-folding of the target and binder during the design process. However, the success of co-folding design varies dramatically, and it is unclear how this relates to the sequence features of the target. Here, we introduce a general approach for identifying linear target peptides within IDRs that are suitable for *de novo* protein binder design. Long IDRs are systematically scanned by dividing them into overlapping peptides that are used as individual design targets. “Bindability” landscapes are generated, which reveal that the tested IDRs have distinct bindable regions interspersed by non-bindable, and that the bindable regions can coincide with functional regions of the IDR. Comparison of many peptide targets identified sequence features of those amenable to binder design, including a moderate fraction of charged and hydrophobic residues, and a low fraction of secondary structure breakers. Further, we show that bindability is positively correlated to the ability of the sequence pattern to form amphipathic secondary structure elements in the bound state, as captured by the hydrophobic moment. Together, these findings aid binder design to perturb IDR-dependent cellular functions and offer insights into general principles of IDR recognition by natural and designed binding partners.

## Introduction

Intrinsically disordered regions (IDRs) and proteins (IDPs) lack a fixed three-dimensional structure but are crucial for the regulation of the cell cycle, signaling and transcription, among other functions (Wright and Dyson 2015; Holehouse and Kragelund 2024). The dysregulation of IDRs is involved in a range of disorders, which makes such proteins attractive as drug targets, but their lack of structure makes them hard to bind and modulate, e.g. with small molecule drugs (Uversky et al. 2008). Some regions of IDRs become ordered, i.e. folded, upon binding their natural interaction partners (Wright and Dyson 2009). Designed proteins that mimic this behaviour and bind specific IDRs could be valuable as therapeutics, research tools for modulating protein function *in vitro* and *in vivo* (C. Wang et al. 2026), or as alternative affinity reagents to antibodies that recognize linear epitopes (Forsström et al. 2015). However, structural flexibility has made IDRs challenging targets for structure-based design of protein binders (Löhr et al. 2026).

Recent advances in AI-driven protein design have made it possible to target IDRs with *de novo* protein binders (Watson et al. 2023; Pacesa et al. 2024). In one approach, the algorithm is provided with only the target amino acid sequence without specifying any three-dimensional coordinates, allowing the target and binder structure to co-fold during the design (Vázquez Torres et al. 2024; C. Liu et al. 2025). These “sequence-only” methods allow the conformational preferences of the target sequence to be reflected in its bound structure without being specified in advance. Sequence-only approaches have produced binders against functionally important disordered peptides (Vázquez Torres et al. 2024; C. Liu et al. 2025; Sun et al. 2025; Yi et al. 2026; McNamara-Bordewick et al. 2026). However, success rates of sequence-only binder design vary dramatically, suggesting that some IDRs are more amenable to binder design than others.

The properties of IDRs that take part in protein-protein interactions in nature have been thoroughly studied. IDRs predominantly interact with other proteins through short motifs of 3-10 residues that fold upon binding to their partners (Tompa et al. 2014), although longer motifs are also used (Mohan et al. 2006). Typically, IDR sequences are enriched in polar and secondary structure breaking residues (glycine and proline), whereas interaction motifs have an amino acid composition that resembles the composition of folded proteins (Fuxreiter et al. 2007). Flexibility is key to the function of many IDRs, which may have favored the evolution of sequences that avoid stable interactions. Recently, large-scale binder design campaigns have outlined the principles of viable targets for *de novo* binder design against folded domains (Wenckstern et al. 2026). As IDR interactions tend to be linear and local, they may be amenable to sequence-based analysis of features that encode successful binder design. However, there is little systematic information on which features determine the bindability of disordered peptides or how suitable regions within longer IDRs should be selected for binder design.

Here, we develop a strategy for identifying peptide targets in long IDRs that are amenable to sequence-only binder design – hereafter referred to as bindability (Fig. 1a). The target IDR is divided into partially overlapping peptides that are each subjected to sequence-only binder design. Systematic scanning of IDR peptides from five proteins revealed substantial differences in predicted bindability of peptide targets. The linear peptides most amenable to binder design have moderate fractions of hydrophobic and charged residues, and a low fraction of secondary structure breakers. By designing binders against a set of peptides with constant amino acid composition but variable order, we show that sequence patterns that can form amphipathic secondary structure elements have a higher binder design success rate. We find that the hydrophobic moment in helix or strand conformation are both good predictors of amenability to design. Together, these results establish a strategy for identifying bindable regions within disordered proteins and provide practical guidelines for selecting target peptides. In addition, we find that co-folding design campaigns need to consider that bound complex can include residual disorder in the peptide target, which requires metrics that focus on segments that fold upon binding. In all, we provide an approach to guide and evaluate future IDR *de novo* binder design campaigns and give generalizable information on the principles of IDR interaction with natural and engineered ligands.

**Figure 1.**
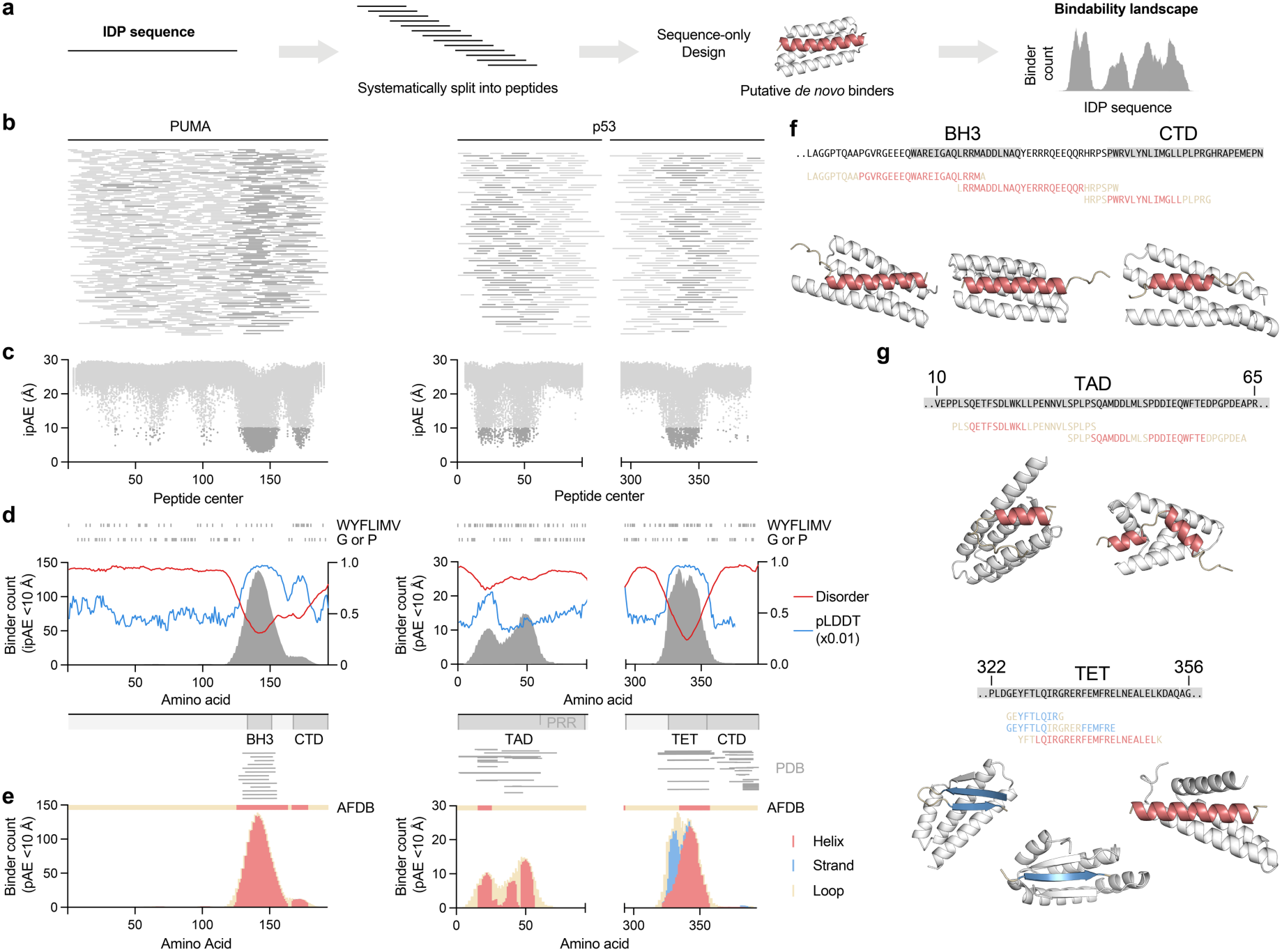
Systematic scanning of IDRs by *de novo* binder design generates bindability landscapes. **a)** The IDR is split into overlapping peptides, and each peptide is used as the target for “sequence-only” design and scored by structure predictors to assess “bindability”. **b)** IDRs of PUMA and p53 were split into overlapping peptides for RFdiffusion binder design. bindable peptides with at least one successful design (AF2 ipAE < 10) are shown in darker grey. **c)** AF2 ipAE for all designs vs. the center of the target peptide shows that certain IDR regions are more successful as targets for binder design. **d)** “Binder count” for each amino acid (sum of 1/n, where n is the peptide length, for each design ipAE < 10 Å) is high, in most cases, when disorder prediction using metapredict v3 (red) (Emenecker et al. 2021) is low, or when pLDDT (blue) of the isolated IDR (AlphaFold Protein Structure Database, AFDB) is high. Binder count is also high for peptide regions that are folded upon binding in X-ray or NMR structures in the Protein Data Bank (PDB). **e**) The binder count for each amino acid separated into helix, strand or loop depending on the secondary structure formed in the design. Secondary structure for peptides bound to designs broadly agrees with the AFDB prediction for the isolated IDR. **f**) Example designs bound to their target peptides, targeting the BH3 motif and CTD of PUMA. **g**) Example designs for the TAD of p53, and TET of p53 showing that overlapping peptides can occupy different secondary structures upon binding different designs.

## Results

### Systematic scan of PUMA and p53 IDRs reveal peptide regions amenable to binder design

We set out to identify regions within long IDRs that are amenable to *de novo* binder design and to eventually identify the sequence determinants that correlate with bindability. Natural binders of IDRs typically recognize short linear peptide targets within the disordered protein sequence, suggesting that binding determinants are primarily encoded locally in the amino acid sequence. Thus, we divided long IDRs into short, overlapping peptides that were independently subjected to sequence-only binder design (Fig. 1a).

Initially, we adopted a peptide tiling approach to two archetypical IDRs: PUMA and p53. PUMA is disordered in isolation but contains a peptide region (BH3 motif) that can undergo folding-upon-binding to a single contiguous α-helix upon interacting with a folded binding partner (Nakano and Vousden 2001; Day et al. 2008; Rogers et al. 2013). p53 features two disordered regions separated by a central folded domain, and the disordered regions can be involved in numerous peptide-protein interactions, including folding-upon-binding to a variety of α-helix and β-strand conformations (Joerger and Fersht 2008; H. Wang et al. 2023).

The sequences of p53 and PUMA IDRs were split into peptides of between 7 and 31 amino acids (aa), spaced with 2 aa intervals (Fig. 1b), and each was used as a target for RFdiffusion sequence-only design with 20 backbones per peptide and 6 MPNNsol sequences per backbone (Dauparas et al. 2022; Goverde et al. 2024), resulting in ∼25,000-100,000 designs per IDR. We scored binders by average interface predicted aligned error (ipAE) from AlphaFold2 (AF2) initial guess (Bennett et al. 2023) that measures the prediction accuracy for the relative location of the two chains, where low ipAE correlates with binder success (Bennett et al. 2023; Johansen et al. 2025; Overath et al. 2025). For both PUMA and p53, most peptide-binder complexes had high ipAE, 20–30 Å, and are presumably non-binders (Fig. 1c). However, for peptide targets within particular regions of the IDR, we obtained a much greater range of ipAE, including designs with ipAE<10 Å. This suggests that systematic binder design identifies regions in IDRs that are more amenable to this sequence-only binder design.

Design campaigns frequently use a fixed threshold as success criteria, e.g. ipAE<10 Å. Counting each instance of when an amino acid of the IDR features in an ipAE<10 Å complex, normalized for length of the target peptide, henceforth “binder count”, builds a landscape of the IDR regions amenable to binder design (Fig. 1d). We reasoned that bindable regions should correlate with local decreases in predicted disorder, much like folding-upon-binding peptides in natural IDRs (Mohan et al. 2006). Similarly, regions of local high AlphaFold confidence score pLDDT for isolated IDRs (e.g from the AlphaFoldDataBase (AFDB) have also been proposed as a signal for peptide regions likely to undergo interactions (Piovesan et al. 2022). Broadly, local peaks in pLDDT and local decreases in disorder prediction (Emenecker et al. 2021) coincided with peaks in binder count (Fig. 1d) However, some regions with high binder counts lacked corresponding peaks in pLDDT, such as the region around residue 50 in p53 (Fig. 1d).

Bindable regions in PUMA and p53 could also overlap with motifs known to be involved in folding-upon-binding interactions or homo-oligomerization. For PUMA, the greatest peak in binder count aligned with the BH3 motif, which is the only region of PUMA found in complexes in the Protein Data Bank (PDB) (Fig. 1d). Interestingly, there is an additional binder count peak within the CTD, a region of PUMA recently proposed to have a role in membrane and protein interactions (Pemberton et al. 2023). For p53, binder count coincides with the TAD and TET regions that feature in the PDB as part of complexes (H. Wang et al. 2023). A notable exception is the p53 CTD, which has only a minor peak in binder count, but is well represented in PDB complexes (H. Wang et al. 2023).

Sequence-only design involves co-folding of peptide target and *de novo* binder, so secondary structure preferences of the peptide regions could influence the secondary structure observed in peptide-binder complexes. For PUMA, peptides were overwhelmingly helical in binder complexes (Fig. 1e,f), whereas for p53 both helix and strand conformations were observed (Fig. 1e, g). Interestingly, there are examples where the same p53 TET region could be in different secondary structures depending on the *de novo* binder (Fig. 1g). Generally, the regions resulting in helix-recognizing binders corresponded to helical regions in the AFDB, whereas regions resulting in strand-binders were coil in the AFDB. The secondary structures in the designed complexes most resemble those found in complexes in the PDB (Fig. S1a).

### Residual disorder in bound complexes affects scoring of structure predictions

To avoid interactions with the free N- or C-termini, the target peptides were extended by 10 amino acids of the IDR, at both termini, and scored again (by AlphaFold3, AF3) (Abramson et al. 2024) (Fig. 2a). However, residues in the extended peptides likely do not contact the binder and remain disordered in the complex, so binders that pass the initial threshold may have high ipAE, low pLDDT, values when scored in the context of extensions (Fig. 2b,c) i.e. metrics are compromised by the disordered flanking regions. To focus on the regions that fold-upon-binding, we averaged scores for residues from the original target peptide (henceforth, pLDDT, ipAE, Fig. 2b). This considerably improved scores relative to those averaging over the extended peptide (henceforth, pLDDT-ex) (Fig. 2b,c; S1b-e). With this correction, we compared the AF2 and AF3 scores and found that for designs with AF2 ipAE <10 Å, only 43% PUMA and 19% of p53 designs also had AF3 ipAE <10 Å (Fig. 2d). Second, we averaged scores for residues that form non-loop secondary structures (helix or strand) in the complex, for the design peptide (e.g. pLDDT-ss) or the extended (e.g. pLDDT-ex-ss), which also improved the scores (Fig. 2b,c, Fig. S1b-e). Overall, this suggests that the metrics commonly used for structure prediction should be adapted to take account of residual disorder in binder-target complexes of IDRs.

**Figure 2.**
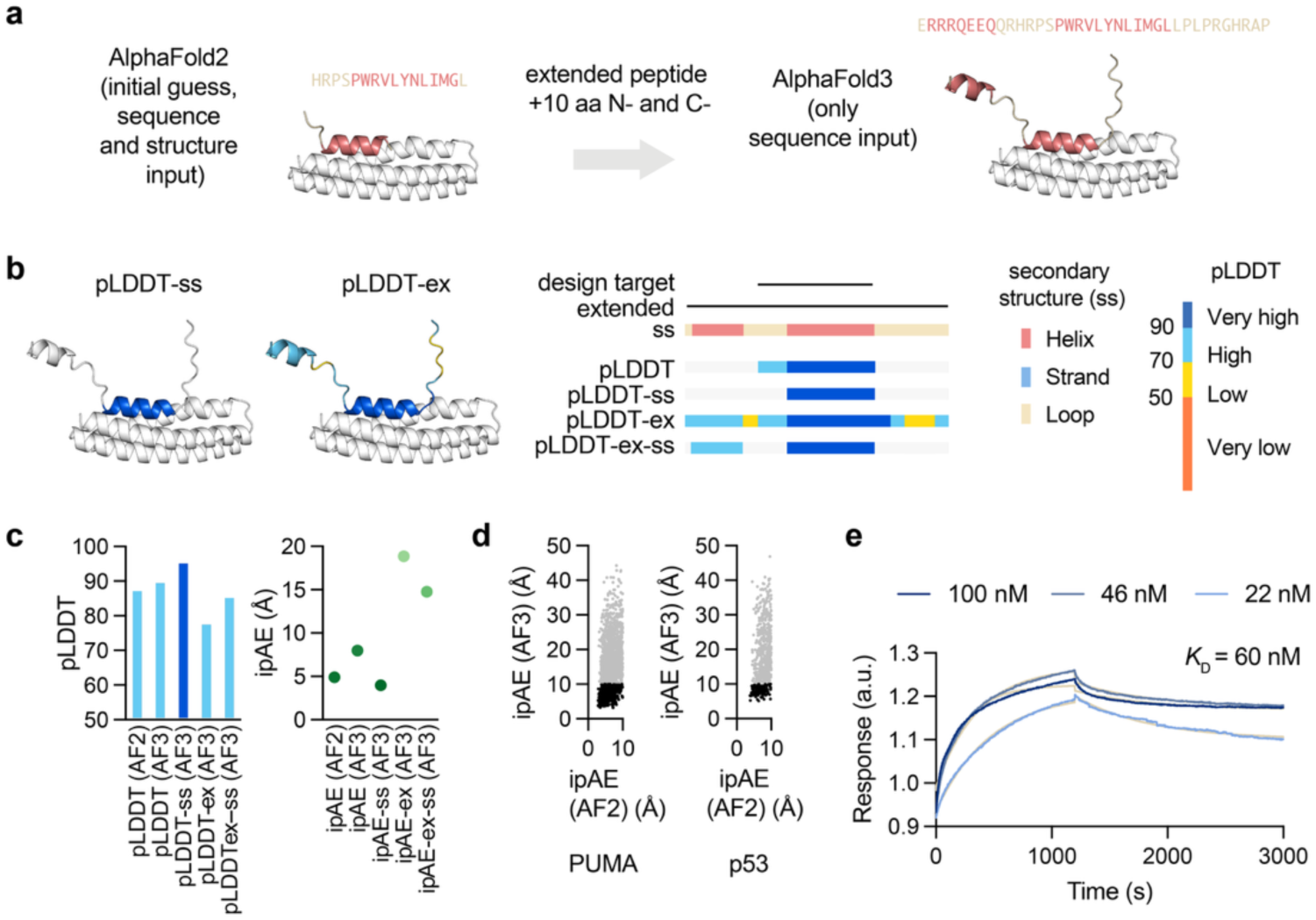
Scoring only those amino acids that fold-upon-binding improved AlphaFold scores. **a)** To test binders for their ability to bind the target peptide in the context of a longer IDR, AF3 screening was conducted with the target peptide extended by 10 additional amino acids at the N- and C-termini. Illustrated for PCB1, a binder for the PUMA CTD, coloured by secondary structure (ss) in the bound peptide **b)** AF3 pLDDT averages calculated with the extended peptide (-ex), or subsets of the amino acid scores, focusing on the original target peptide, the presence of (non-loop) secondary structure (-ex-ss), or both (-ss). Residues in grey were excluded from the average. Shown for pLDDT, but equally applicable to ipAE. **c)** Scores for PCB1 improved when: only using the design peptide, only the secondary structure, or both. **c)** Only a fraction of the AF2 predicted binders (ipAE <10 Å) were (ipAE <10 Å) by AF3 scoring **e)** PCB1 bound its target peptide with mid-nM *K*_D_, assessed by BioLayer Interferometry.

To test the use of metrics that focus on the segments that fold upon binding, we experimentally characterized a PUMA CTD binder PCB1 (Fig 2a), which had pLDDT-ss >90 and ipAE-ss <5 Å (Fig 2d), but relatively poor pLDDT-ex and ipAE-ex scores. PCB1 could be expressed, purified (Fig S2a,b) and bound a PUMA CTD peptide with high affinity (*K*_D_ = ∼60nM) (Fig. 2e, S1f). Similar to other binder design campaigns (Overath et al. 2025), a design selected using appropriate AlphaFold *in silico* metrics has a reasonable chance of subsequent experimental success.

### Tolerance to disordered target extensions varies across AlphaFold confidence metrics

To assess how flanking residues affect AF3 confidence metrics, we used the 13-residue α-helical ALFA-tag peptide (Götzke et al. 2019) and a set of 194 previously designed binders filtered by the ipAE cutoff of <10 Å as a controlled model system (Pinheiro et al., 2025). To mimic non-bindable IDRs surrounding a binding epitope, we extended the ALFA-tag with glycine-serine (GS) repeats at the N-terminus, C-terminus or both. Each extended target was then predicted with each binder from the set using AF3 (Fig. 3a).

**Figure 3.**
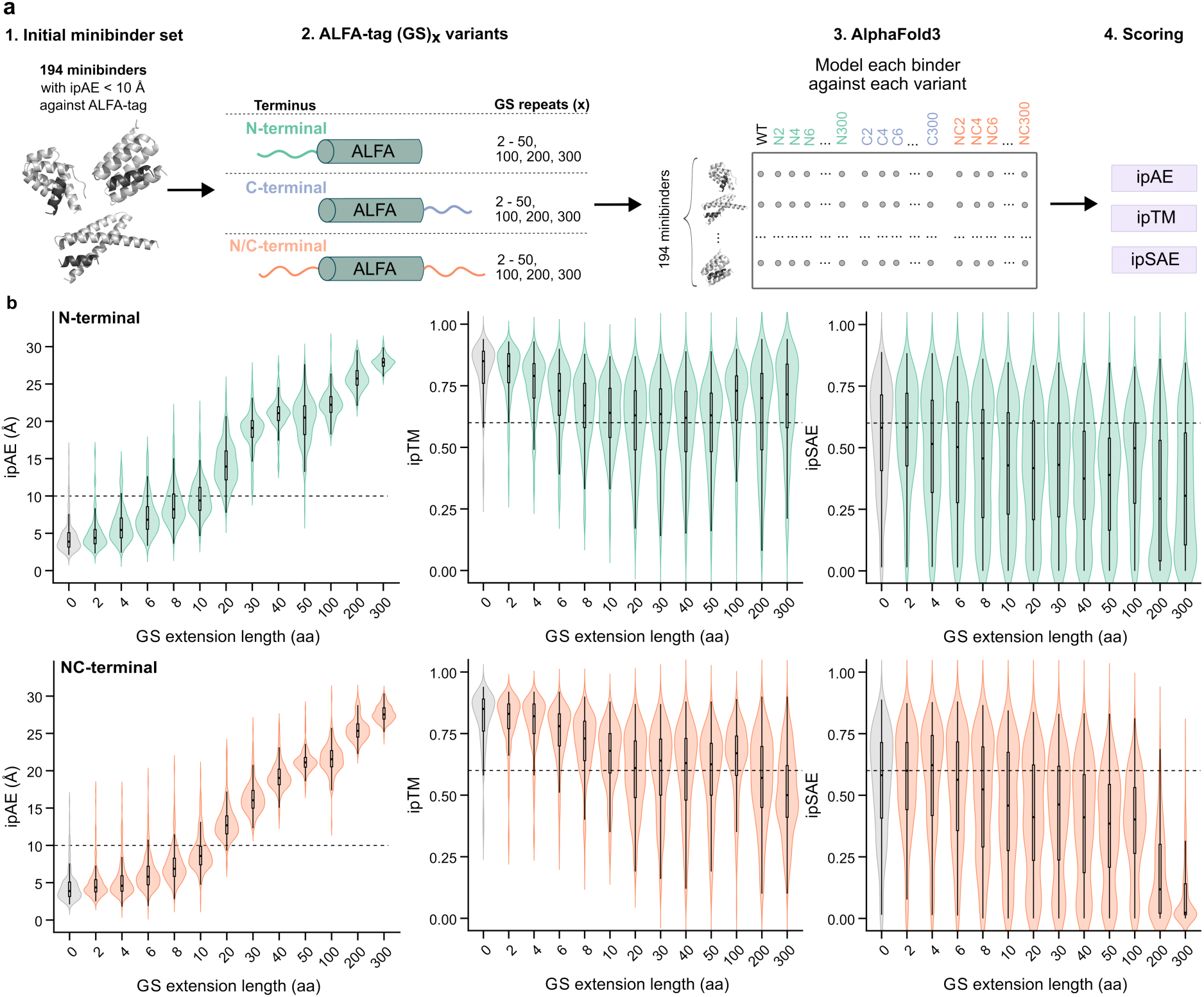
Behavior of AlphaFold confidence metrics in relation to increasing disorder extension lengths around a target epitope. **a)** 194 ALFA-tag binders (ipAE < 10 Å) from a previous campaign were predicted in complex with α-helical target peptide ALFA-tag extended by a defined number of glycine-serine (GS) repeats from its N-, C- or both termini. **b)** Distribution of confidence metrics - ipAE, ipTM, ipSAE (pAE and distance cutoffs = 10 Å) - for N- and NC-terminal GS extension length for all predicted binders. The dashed horizontal line indicates the predefined threshold of 10 Å or ipTM/ipSAE score of 0.6. The shape of the violins illustrates the density of the data. Boxplots within the violin plots show the median, interquartile range (IQR) and 1.5X IQR (whiskers).

When scored by ipAE, confidence progressively decreased with extension length: 93% of complexes failed a 10 Å threshold with a 20-residue extension and all failed with a 100-residue extension. This further emphasises that while ipAE can be used for scoring binders of IDRs, it requires the peptide target to be cropped close to the bindable region. Often, it is desirable to include larger peptides to explore more binding determinants for specificity and affinity, which led us to explore how other metrics are affected by flanking disorder in the complex.

Interface predicted TM-score (ipTM) and the recently described interface predicted structural accuracy estimate (ipSAE) should be less susceptible to disorder. While ipAE averages prediction error across inter-chain residue pairs, ipTM downweighs poorly predicted residue pairs, and ipSAE further restricts the calculation to include only confident and proximal inter-chain residue pairs (Dunbrack 2025). We analyzed all ALFA-tag binders across GS extension lengths using ipTM and ipSAE. Most complexes retained favorable ipTM values (>0.6) with long extensions. However, ipTM showed a non-monotonic dependence on extension length, where the confidence starts increasing again at extensions longer than 40 residues (Fig. 3b, Fig. S3a), a behavior that has been described previously (Dunbrack, 2025). N-terminal, C-terminal, and combined N/C-terminal extensions produced highly similar trends, suggesting that extension length is the dominant determinant of confidence score changes, rather than its position.

Compared to ipAE, ipSAE is also more tolerant to disordered extensions, but, unlike ipTM, exhibited a biphasic response, with about half of the binders dropping to near-zero confidence levels while the remaining binders were relatively unaffected. The near-zero scores for long extensions at either terminus has been reported previously (Dunbrack, 2025). This extension dependence was largely insensitive to the choice of cutoffs for pAE and distance used in calculating ipSAE (Fig. S3b), and to the sequence of the extension (Fig. S3c, d). Analysis of individual binders across extension lengths showed the same general behavior observed at the population level (Fig. S3e). Finally, pairwise comparison showed that the three metrics provided similar, but not identical information, particularly at longer extensions where complexes could fail the ipAE cutoff while remaining favorable by ipTM or ipSAE (Fig. S3e). Although ipTM and ipSAE were correlated, 37% of complexes showed high ipTM but low ipSAE while none showed the reverse, highlighting the difficulty of defining consistent thresholds across metrics. Together, these results show that ipTM and ipSAE are less sensitive to non-bindable target extensions than ipAE, although all three metrics exhibit length-dependence.

### Refining IDR tiling can allow for efficient binder prioritization

Next, we asked whether local metrics such as ipTM and ipSAE improve binder prioritization in IDR tiling campaigns against three long consecutive IDRs with few resolved structures in the PDB and important roles in neurons: the GluN2B C-terminal domain (Warnet et al. 2021), α-synuclein, and the peripheral nervous system isoform of tau (PNS-tau). To reduce computational costs, we used a fixed peptide length of 20 or 25 amino acids with varying tiling intervals, resulting in ∼12,000-32,000 designs per IDR. For all three IDRs, the IDR tiling revealed distinct bindability landscapes along each sequence with large variation in design success rates. While relatively few designs passed the ipAE <10 threshold, the ipAE distribution identifies potentially bindable regions with scores of 10-20 Å, similar to the N-terminal 100 aa of PUMA (Fig. 1c). Only some of these bindable regions coincide with local decreases in predicted disorder (Fig. 4a-d). This indicates that RFdiffusion also can identify bindable regions in sequences that are not part of its training data.

**Figure 4.**
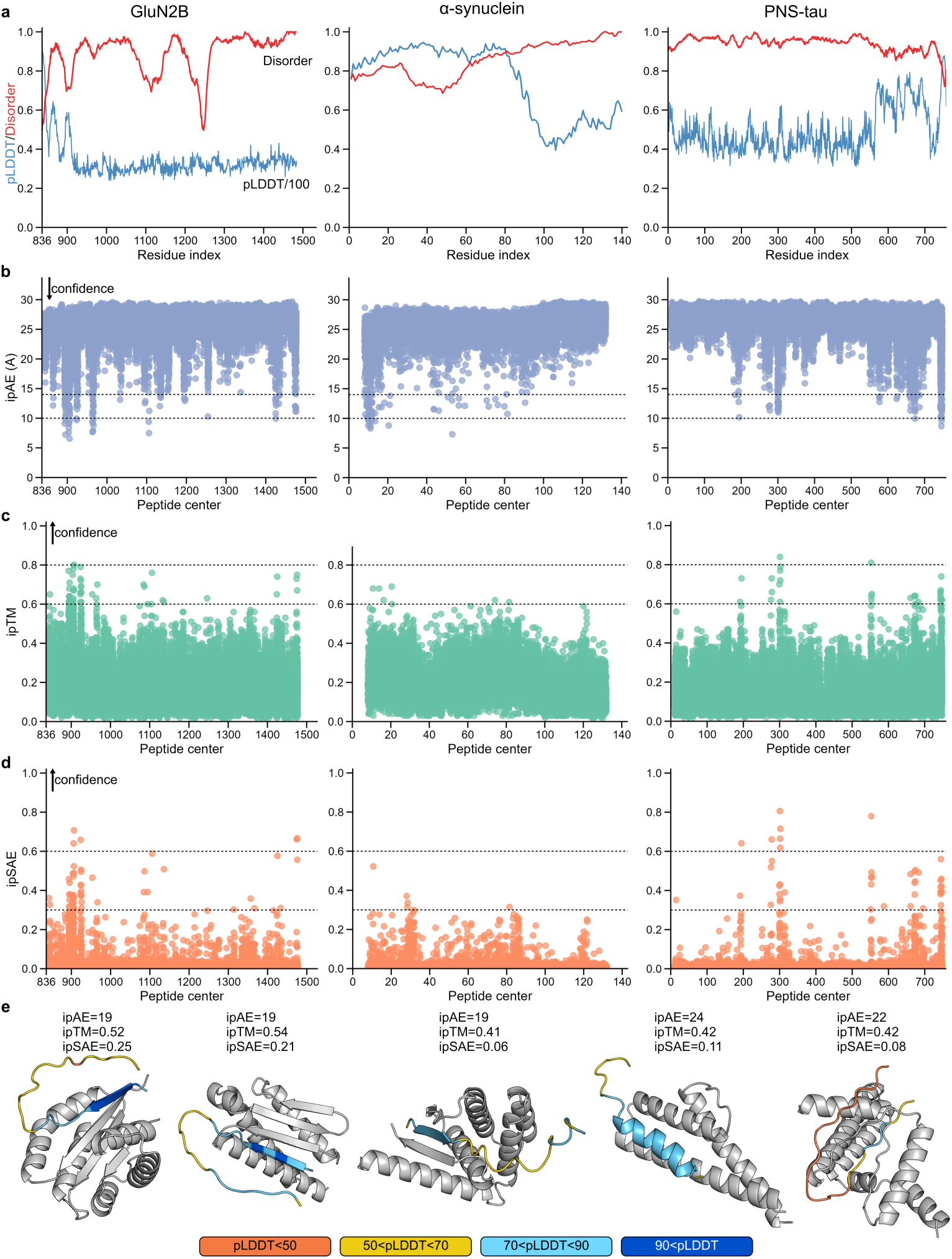
Systematic sequence-only design of GluN2B cytoplasmic tail, α-synuclein, and PNS-tau. **a)** Predicted disorder and predicted local distance difference test (pLDDT/100) scores for each IDR. **b–d)** The ipAE **(b)**, ipTM **(c)**, and ipSAE **(d)** scores of all binder designs plotted against the center residue of the corresponding target peptide. ipSAE scores were calculated with distance and pAE cutoffs of 10 Å each. Stringent and relaxed cutoffs for each are shown by dashed lines. With ipAE, the confidence of binding interaction increases when the score goes down, whereas confidence increases when ipTM and ipSAE scores increase. Main bindable regions were identified at residues 900–950, 1100–1150, and 1450–1484 in GluN2B; 10–30 and ∼120 in α-synuclein; and ∼200, 250–300, and 550–700 in PNS-tau, with the latter overlapping the microtubule-binding region. ipTM and ipSAE were calculated by AF3score based on the AF2 models **e)** Binders and peptides from the IDR tiling campaign against PNS-Tau with large variation in local pLDDT of the target. Each residue in the target peptides is colored according to its pLDDT score, binders are in grey.

For all three IDRs, the confidence metrics identified largely the same regions asbindable, however they differed in stringency. ipAE was the most permissive score, yielding more binder hits per peptide (Figure 4b). ipTM and ipSAE provide a clearer separation between high- and low-confidence designs with sharply defined peaks (Fig. 4c, d). For GluN2B, we compared the overlap between hits identified by the three scores using stringent and relaxed thresholds and observed some overlap, particularly between ipTM and ipSAE (Fig. S4e). Despite identifying similar regions of bindability, the different confidence metrics and cutoffs prioritize different designs. To identify target peptides with residual disorder in the binder complexes, we examined peptides with large variations in pLDDT scores. The predicted complexes show that only a small part of these peptides interacts with the binder, while the remaining residues stay disordered (Figure 4e). These complexes showed relatively unfavorable ipAE scores despite having moderate ipTM scores. In agreement with the previous results, this suggests that ipTM is more tolerant to residual disorder in the predicted complex.

RFdiffusion predominantly produces α-helical complexes (Figure 4e), so we wanted to test whether a secondary structure bias during the design process changes the bindability landscape. We repeated GluN2B IDR tiling while biasing the target peptides toward α-helical, β-strand, or loop conformations (Figure S4). In the unbiased and loop-directed campaigns, only six peptide targets yielded binder hits (21 and 86 total binders, respectively). In contrast, helix- and strand-biased campaigns identified hits for 14 and 19 targets, respectively, with ∼5-fold increases in total binder counts compared to the unbiased campaign (helix: 113, strand: 111). The same peptides are identified as bindable with and without secondary structure bias, which suggests that the bias affects the efficiency of the diffusion design process, but not the peptides predicted as bindable.

### Identification of sequence features associated with successful binder design

The data from systematic tiling of different IDRs allowed us to ask which physicochemical properties of a linear peptide target influence its amenability to binder design. We analyzed all peptide targets from all IDR tiling campaigns presented above. We compared a range of physicochemical descriptors, including sequence length, fraction of charged residues (FCR), net charge per residue (NCPR), and fraction of proline, glycine and hydrophobic residues with the distribution of average ipAE for all binders against each peptide target (Fig. 5). While the median average ipAE varied little due to the large proportion of failed designs, the percentage of peptide targets with an average ipAE below a confidence threshold of 14 Å (pass rate) differed substantially.

**Figure 5.**
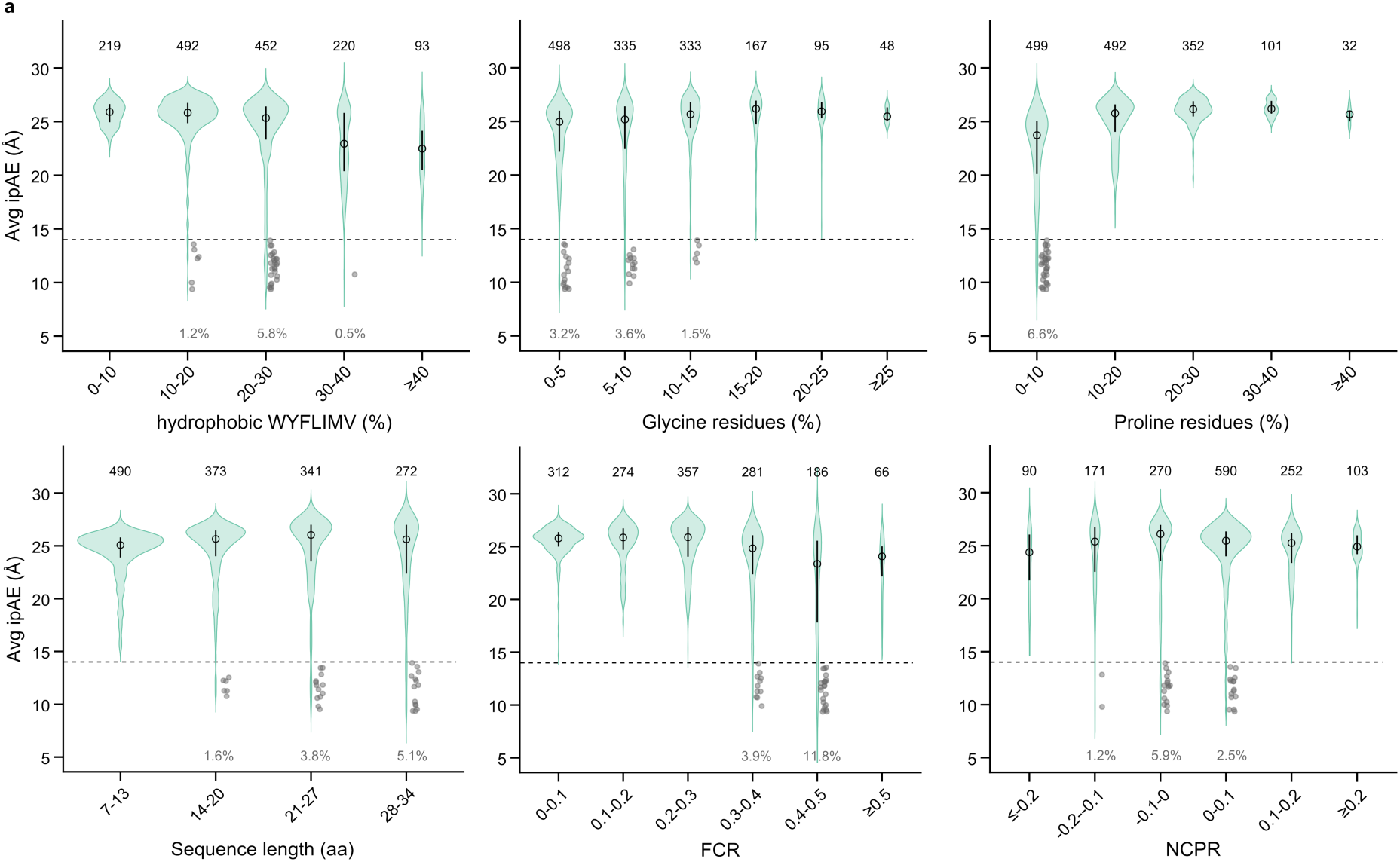
Physicochemical sequence features associated with successful binder design across IDR peptides. **a)** Peptide targets from all IDR tiling campaigns were analyzed using LocalCIDER to examine the relationship between peptide sequence properties and the average ipAE of their predicted binders. The analyzed features included hydrophobic residue content (no alanine), glycine content, proline content, sequence length, fraction of charged residues (FCR), and net charge per residue (NCPR). The dashed horizontal line indicates the predefined average ipAE threshold of 14 Å, and individual grey points denote peptides with one or more predicted binders passing this threshold. The number of peptide targets in each bin is shown above. Numbers at the bottom of the panels are the fraction of epitopes passing the threshold. The shape of the violins illustrates the density of the data. Median ± interquartile range is shown as black.

Burial of hydrophobic groups is a major driver of protein interactions, and accordingly, successful binder design was associated with a moderate fraction of hydrophobic residues with higher levels of hydrophobicity being detrimental. The highest pass rate (5.8%) was observed for peptide targets containing 20–30% hydrophobic residues.

In most binder-peptide complexes, the target adopts regular secondary structure elements, whereas IDRs are often rich in structure-breaking residues. Binder design pass rates decreased with increasing content of both glycine and proline residues. No peptide targets with ≥15% glycine and ≥10% proline content passed the threshold. Within the PUMA and p53 campaigns, where peptide target length was varied, none of the 7-13 residue peptides passed the average ipAE threshold, while pass rate increased across the longer length groups. This suggests that RFdiffusion prefers peptide sequences capable of forming secondary structures upon binding.

No peptide without charged residues passed the threshold, suggesting that charges are important for successful binder design. Peptide targets with a FCR between 0.3 and 0.5 displayed the broadest distributions of ipAE values, whereas no hits were observed below 0.3 or above 0.5. The relationship with net charge per residue (NCPR) was less pronounced, with successful predictions predominantly observed for near-neutral epitopes. Overall, binder design success was associated with multiple physicochemical properties of the target sequence and not always in a monotonic relationship. Similar trends were observed with a more stringent ipAE threshold of 10 Å.

### Secondary-structure-dependent hydrophobic patterning influences binder design success

Next, we hypothesized that the pattern – in addition to composition – affected the success of binder design. Most peptide targets fold upon binding to adopt secondary structures such as α-helices or β-strands in the complex. Depending on the pattern, hydrophobic residues will end up in different arrangements in secondary structure elements, and interface burial of hydrophobics in one arrangement may be more feasible than in others. To be on the same face, residues should be spaced 3 or 4 residues apart in an α-helix and 2 residues apart in a β-strand. The patterning of hydrophobic residues can be quantified as the hydrophobic moment (µH), which describes the mean vectorial hydrophobicity of a sequence when folded into an α-helix (µH-h) or β-strand (µH-s) (Eisenberg et al. 1982; Eisenberg et al. 1984).

To investigate the effect of residue patterning, we designed binders against a series of model peptides with fixed composition, but different patterns (Fig. 6a). The peptides in the series consisted of 5 hydrophobic residues (leucine, L, or isoleucine, I) and 7 hydrophilic residues (asparagine, N) flanked by charged residues. Sequences with β-branched isoleucine were included to increase strand propensity and design campaigns were run either without any secondary structure bias (Fig. 6b, d) or with β-strand bias (Fig. 6c, e). Isoleucine-containing peptides had consistently lower helix content in complexes, and a sporadically higher strand content (Fig. 6b, c). The correlation of µH with secondary structure adopted by the peptide in the predicted complexes was strong for α-helices and moderate for β-strands (Fig. 6b, c). µH-h correlated significantly with binder design pass rate at an ipAE threshold of 10 Å, whereas no significant relationship was observed for µH-s (Fig. 6d, e). This may reflect strong α-helical preference of some of these peptides, as sequences with high µH-h and low µH-s could still make an α-helix even when β-strand secondary structure was specified.

**Figure 6.**
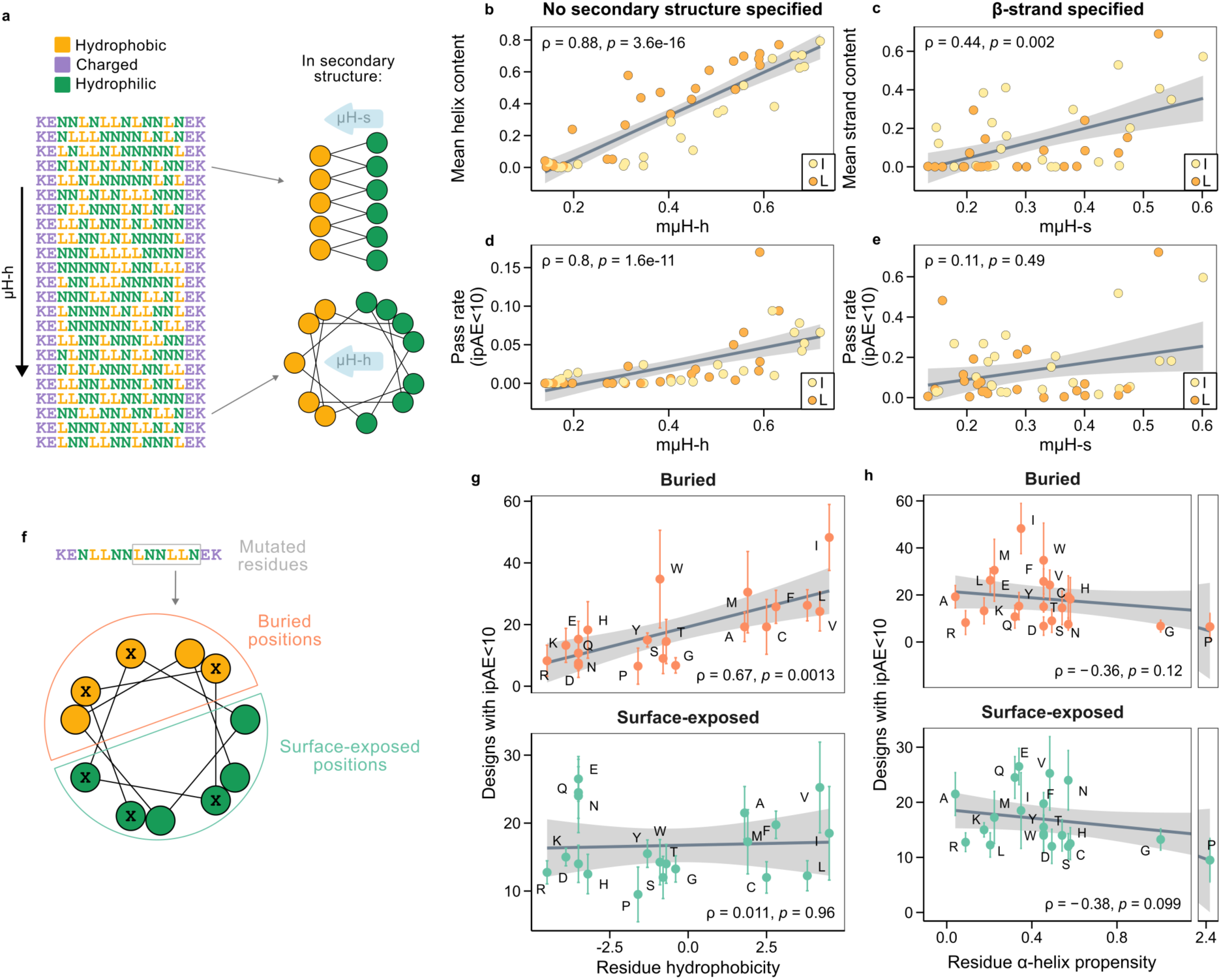
Binder design success correlates with propensity to form amphipathic secondary structures. **a)** Schematic representation of peptide variants with identical amino acid composition but different hydrophobic residue patterning, resulting in varying hydrophobic moments for α-helical (µH-h) and β-strand (µH-s) conformations. **b-e)** Correlation of maximum hydrophobic moment in a 12-residue window with predicted secondary structure in peptide **(b, c)** and binder design pass rate (ipAE < 10 Å; **d, e**). **f)** Schematic representation of the mutational scan distinguishing buried and surface-exposed positions in an α-helical peptide. **g-h)** Relationship between residue hydrophobicity (Kyte-Doolittle scale) **(g)** and α-helix propensity (lower values correspond higher propensity) **(h)** and the mean number of binder hits for substitutions at buried and surface-exposed positions. Spearman correlation coefficients (ρ) and associated p-values are indicated. Error bars are +/- standard error of mean. Shading around trendlines shows the 95% confidence interval.

The highest design pass rates were observed for an idealized amphipathic α-helix. To investigate the contribution of individual residues, we substituted three buried and three solvent-exposed positions to all 20 common amino acid residues in a symmetric version of the sequence with one asparagine residue less (Fig. 6f). For buried positions, the design pass rate correlates strongly with the hydrophobicity of the substituted residue (Fig. 6g top). For solvent-exposed residues, there is no correlation with hydrophobicity (Fig. 6g bottom). When compared to the intrinsic helix propensity of the residues, both buried and surface-exposed positions show a slight increase in pass-rate with increasing helix propensity (Fig. 6h). Taken together, these results show that patterning of residues strongly affects how amenable a sequence is to binder design, and this can be rationalized by its propensity to form amphipathic secondary structures.

### Hydrophobic moment predicts peptide bindability

To test whether µH predicts bindability in complex sequences, we mapped µH-s and µH-h onto the sequence of p53 (Fig. 7a). Peaks in µH-s and µH-h qualitatively corresponded to the peaks in binder count, where the induced secondary structure matches µH peaks: High µH-s mainly results in strand binders, whereas high µH-h mainly results in helix binders (Fig. 7a).

**Figure 7.**
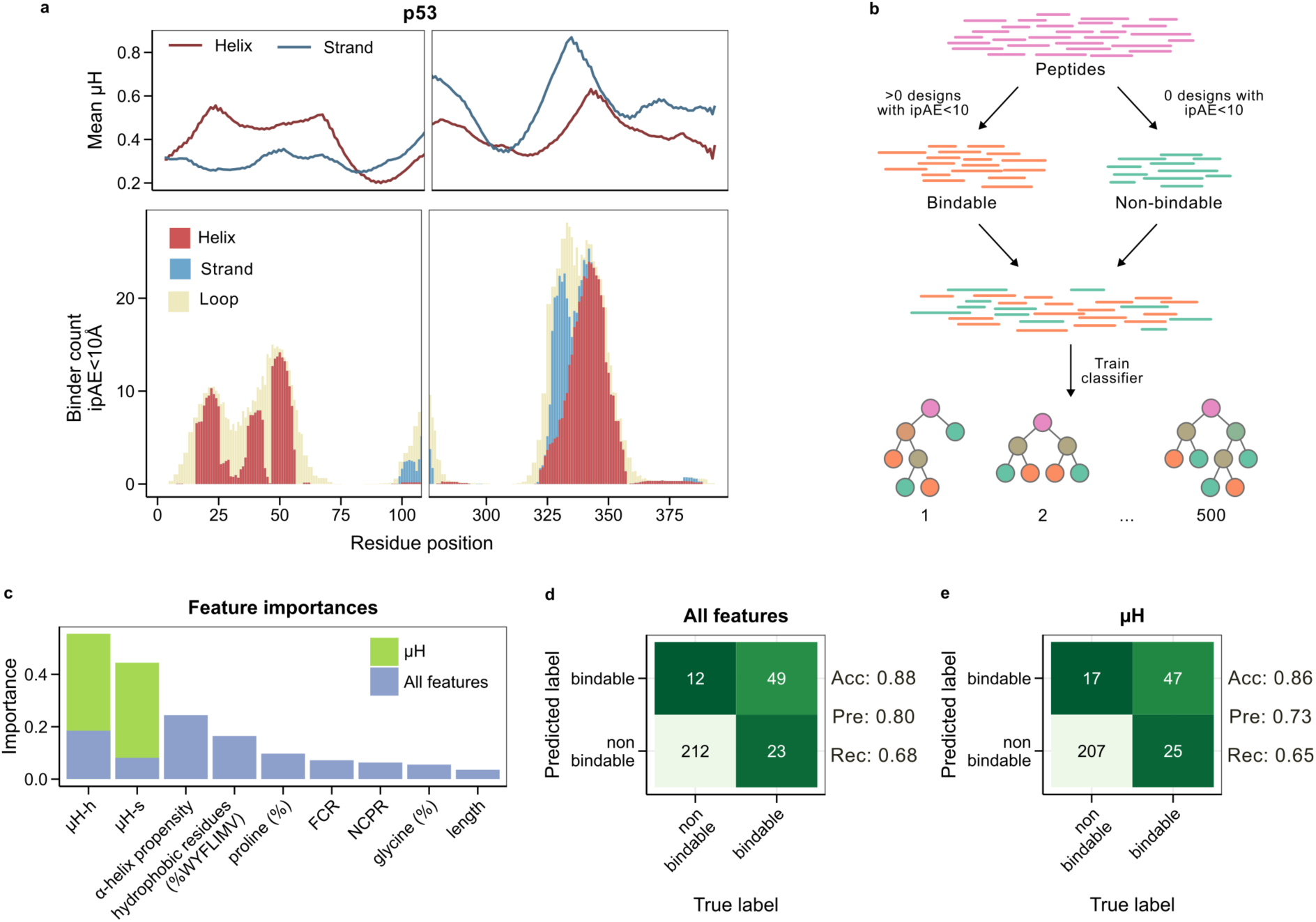
Hydrophobic moment predicts peptide bindability. **a)** Hydrophobic moment calculated for α-helical (red) and β-strand (blue) conformations along the p53 sequence (top), compared with the binder count colored by secondary structure from figure 1e. **b)** Schematic of the classification workflow, in which peptide targets were classified as bindable or non-bindable based on the presence or absence of binder designs passing the ipAE < 10 Å cutoff, followed by training of a random forest classifier. **c)** Feature importance of sequence properties from random forest classifiers. The sum of all importance scores within a model is 1 by definition. **d-e)** Confusion matrices showing classifier performance using all features **(d)** or hydrophobic moment (µH) alone **(e)**. Accuracy (Acc), precision (Pre) and recall (Rec) are indicated.

Next, we tested whether µH can classify peptides as amenable to binder design or not – and compare it to other sequence features. We pooled all peptides from the IDR tiling campaigns described above, resulting in a total of 1476 target peptides. These peptides were classified as bindable or non-bindable based on whether they had at least one binder design with ipAE < 10. Peptides were divided into a test set, and a training set that was used to train random forest classifiers based on physicochemical features (fig. 7b). The most important features in predicting bindability were µH-h, hydrophobic residue content and helix propensity (fig. 7c). These scores are interdependent, which led us to test a minimal model that classifies only based on µH-s and µH-h. When trained on a range of sequence features, the model showed high accuracy (0.88) and precision (0.80), but lower recall (0.68) (Fig. 7d). The simple model showed a slight decrease in accuracy (0.86) and precision (0.73), mainly due to a higher false positive rate (fig 7e). Nevertheless, the simple model performs remarkably well, suggesting that much of the information of other features is captured in µH. The feature importance showed µH-h as the most important feature followed by µH-s, in agreement with the proportion of helix and strand binders in the data set.

## Discussion

IDRs can interact with binding partners through linear peptide motifs that may adopt different conformations upon binding, depending on the partner. Many successful binder design campaigns against IDRs have targeted functional linear peptide epitopes by sequence-only binder design. However, it has been unclear how successful such approaches would be for other peptides e.g. those of longer IDRs with diverse sequence composition. Here, systematic scanning of peptide targets in five IDRs has revealed substantial variation in predicted bindability, identifying regions amenable to co-folding binder design, and those less amenable. The latter may be more suited for other approaches, such as backbone-focused binder design where the IDR peptide can be “threaded” through a template library designed to have appropriate binding pockets (Wu et al. 2023).

*In silico* co-folding design success was correlated to sequence features of the target peptide, including hydrophobic residues, charged residues and amphipathic secondary structures. Because these features are derived from linear peptide sequences, they may provide generalizable guidelines for selecting target regions across different IDRs. In applications where the exact binding site is less important – e.g. affinity reagents for imaging or induced proximity – systematic scans allow the most bindable region to be targeted. When the binding site is dictated by biology – e.g. when searching for inhibitors of protein interactions – several potential overlapping peptide targets can be evaluated for feasibility by the principles presented here.

Local decreases in disorder propensity, or peaks in pLDDT, have previously been proposed as predictors of natural protein-interaction sites (Mohan et al. 2006; Emenecker et al. 2021; Piovesan et al. 2022). Here, bindability by design coincided with sites of interactions (e.g. BH3 and CTD regions of PUMA, TAD and TET of p53). Thus, bindable linear epitopes by *de novo* design are potential natural protein interaction sites, and systematic scanning could discover such sites within IDRs. Notably, for more highly disordered proteins such α-synuclein, PNS-tau, the N-terminal of PUMA, potentially bindable regions are found that are missed when using structure and disorder metrics. Compared to recent fragment-based approaches (Bret et al. 2024; Lee et al. 2024), our sequence-based approach to discover interaction sites does not require prior knowledge of interaction partners.

Previous guidelines for selection of hotspots for binder design suggest including hydrophobic residues (Watson et al. 2023), consistent with the role of burial of non-polar surfaces in the energetics of protein-interactions. We find that amphipathic secondary structures, captured by a high hydrophobic moment, are strong predictors of bindability, highlighting that it is not enough to include hydrophobic residues, but their arrangement must also allow them to be buried simultaneously in the complex. This may explain why excessive hydrophobicity is not beneficial for amenability to binder design as e.g. hydrophobic residues at opposite sides of a helix are difficult to bury in the shallow interfaces characterizing IDR interactions.

We found that proline residues are highly detrimental to binder design, even before filtering designs for secondary structure formation in the target. This is somewhat surprising, as many peptide binding domains that recognize proline rich sequences - such as SH3, WW and EVH1 - are well-represented in sequence and structure databases. These domains bind peptides in polyproline II conformations, which may be undersampled by RFdiffusion. This may therefore reflect a limitation of the computational design strategy rather than intrinsic amenability to design and highlights potential for future algorithmic improvement. Similarly, we found that peptides <10 residues were relatively unsuccessful as targets for co-folding binder design, which is surprising as motifs of this length are abundant in natural peptide-protein interactions (Tompa et al. 2014). This could also be a limitation of current computational design strategy or could reflect the difference between evolved interactions and one-sided binder design; during evolution short binding motifs could emerge with relative ease (Davey et al. 2015).

The application of systematic *de novo* protein binder discovery for PUMA, p53, GluN2B, PNS-tau and α-synuclein highlights its potential across functionally diverse IDRs involved in cell survival, neuronal signaling and neurodegeneration. Systematic target-region selection could facilitate binder development across a broader range of disordered sequences, including those where functional regions are not yet fully characterized, expanding opportunities to investigate IDR-mediated regulation and develop targeted therapeutic strategies.

## Materials and methods

### Protein design and scoring for PUMA and p53

Full length PUMA (Uniprot: Q9BXH1) was split into overlapping peptides of 31, 28, 25, 22, 19, 16, 13, 10, or 7 amino acids (aa) in length, with 2 aa spacing, 790 peptides in total. Dummy pdbs were created for each peptide to submit to RFdiffusion, with sequence-only design specified using the argument “’contigmap.inpaint_str=[A1-{length}]’” where {length} is the length of the peptide target. 20 binders were generated per peptide, with binder length randomly sampled from the range 70-103 aa (∼16,000 RFdiffusion-generated backbones). For each backbone, 6 sequences were generated using MPNNsol (Dauparas et al. 2022; Goverde et al. 2024), with T = 0.3, sampling all canonical aa apart from cysteine (∼95,000 sequences). Each MPNN generated sequence and structure was scored using AF2 initial guess (Bennett et al. 2023). Predictions for all binders with ipAE <10 Å (and RMSD <1 Å, binder aligned, relative to MPNNsol output structure) were submitted for AlphaFold3 (AF3) scoring. For AF3 submission, the original peptide fragments were extended by 10 aa at both termini (using the natural flanking aa that would appear if the peptide were part of full-length PUMA), only sequences were provided to AF3 (no structures), and multiple sequence alignments (MSA) were disabled. For p53 (Uniprot: P04637), the full-length protein was split into overlapping peptides of 31, 25, 19, 13, or 10 aa in length, with 2 aa spacing. Only peptides with centers 0-94 aa (for N-terminal IDR) or 292-393 (for C-terminal IDR) were submitted for the same RFdiffusion, MPNNsol (generating ∼50,000 sequences total), AF2 and AF3 pipeline as PUMA.

### Systematic in silico binder design screening for GluN2B, PNS-tau and α-synuclein

GluN2B (Uniprot: Q13224), PNS-tau (Uniprot: P10636) and α-synuclein (Uniprot: P37840) were split into 20-25 aa overlapping peptides using 10-aa, 12-aa, and 5-aa intervals, respectively, yielding 64, 63 and 25 peptide targets. RFdiffusion was used to generate 100 binder backbones, followed by ProteinMPNN (Dauparas et al. 2022) to generate 5 sequences per backbone. Binder length was randomly sampled between 75 and 130 amino acid residues. The Glun2B design campaign was repeated with target secondary structure biased towards helix, strand, or loop conformation. For all IDR tiling campaigns, binder-peptide complexes were predicted using AF2 initial guess and initially evaluated using ipAE (Bennett et al. 2023). The AF2-derived models were further used to calculate ipTM (AF3Score) (Y. Liu et al. 2025) and ipSAE scores (Dunbrack 2025).

### Scoring of ALFA-tag extensions

194 previously designed ALFA-tag binders (Pinheiro et al. 2025) with an ipAE <10 Å were predicted as complexes with ALFA-tag fused to GS repeats of 0, 2, 4, 6, 8, 10, 20, 30, 40, 50, 100, 200, or 300 residues to the N terminus, C terminus, or divided between both termini (NC). The unextended ALFA-tag was included as a reference. The prediction was done using AF3 without paired MSA information. ipAE was calculated as the mean pAE across all residue pairs belonging to different chains. ipTM and ipSAE were additionally calculated for each complex. Unless otherwise specified, ipSAE was calculated using PAE and inter-chain distance cutoffs of 10 Å.

### Sequence analysis of IDR target peptides

Disorder propensity was calculated for each sequence using Metapredict online v3 (Lotthammer et al. 2024). Physicochemical sequence properties were analyzed for peptide segments derived from PUMA, p53, GluN2B, α-synuclein, and PNS-tau IDR tiling campaigns (n = 790, 535, 64, 25, 63, respectively). Sequence properties were calculated using CIDER analysis (Holehouse et al. 2017) and included sequence length, fraction of charged residues (FCR), and net charge per residue (NCPR). The fractions of glycine, proline, and hydrophobic residues (W, Y, F, L, I, M, and V) were calculated directly from the amino-acid sequences. Helix propensity of peptides was calculated using AGADIR (V. Muñoz and Serrano 1995; Victor Muñoz and Serrano 1995a, 1995b) (https://github.com/mengqvist/AGADIR) with temperature = 4°C, ionic strength = 0.15 M and pH = 7.0. Target peptides were grouped according to each sequence property, and prediction success was defined as an average ipAE ≤14 Å of all designs generated for the individual peptide. The pass rate was calculated as the number of successful peptides passing the threshold divided by the total number of peptides in each bin.

### Host-guest studies of simplified peptides

The base peptide sequence was KENLLNNLNNLLNEK, and positions 8–13 were individually substituted with each of the 20 proteinogenic amino acids. Design campaigns were performed as described for GluN2B, PNS-tau, and α-synuclein. Designs with ipAE <10 Å were classified as successful. Hydrophobicity was calculated using the peptides R package (Osorio et al. 2015) and the Kyte–Doolittle hydrophobicity scale (Kyte and Doolittle 1982). Residue helix propensities were obtained from (V. Muñoz and Serrano 1995).

### Modelling the properties of an ideal IDR peptide target

Model sequences consisted of seven asparagine residues (N) and five leucine (L) or isoleucine residues (I), flanked by glutamate (E) and lysine (K) residues at both termini. Twenty L/I and N sequence patterns were selected to cover a broad range of µH values. Three additional sequences were included to represent idealized β-strand (KENLNLNLNLNLNNEK), α-helix (KENNLLNNLNNLLNEK), and clustered hydrophobic residue (KENNNLLLLLNNNNEK) patterns.

Design campaigns were performed using the same settings as fo GluN2B, PNS-tau, and α-synuclein. Designs with ipAE <10 Å were classified as successful. The pass rate was calculated as the number of passing designs divided by the total number of designs (500 per peptide).

Hydrophobic moment was calculated using the peptides R package (version 2.4.6; (Osorio et al. 2015)) with angles of 100° and 160° for α-helices and β-strands, respectively. For model sequence-patterning analysis, the maximum hydrophobic moment within a 12-residue window was used, whereas the full peptide length was used for peptides from the natural proteins.

Secondary structure content was calculated using the Bio.PDB.DSSP module in Biopython (version 1.76; (Hamelryck and Manderick 2003; Hekkelman et al. 2025)). For simplicity, secondary structure assignments were grouped into three categories. Α-helix (4-12), 3-10 helix and πhelix were all mapped to helix, Strand and isolated beta-bridge residue were mapped to strand and everything else was designated as disordered loop.

### Random forest classifier training

To train the model, the RandomForestClassifier class from the sklearn.ensemble module of Scikit-learn (version 1.9.1) was used. 20% of the dataset was not included in the training and used as a test set. Standard model parameters were used except for the number of trees (n_estimators) which was increased from 100 to 500. Seed was set to 42 for every random process (Pedregosa et al., 2011).

### Statistical analysis

All correlation coefficients are calculated as Spearman rank correlations using the ggpubr R package (version 0.6.0). Linear trendlines are drawn using the ggplot2 R package (version 4.0.2) geom_smooth function and shading represents 95% confidence interval. Other R packages used for data processing and visualization include tidyverse (2.0.0), readxl (1.4.3), patchwork (1.3.2), ggrepel (0.9.6), ggbreak (0.2.2) and reshape2 (1.4.4).

## Acknowledgements

J.M.R was supported by Novo Nordisk Foundation, (NNF25OC0100883), the NNF Center for Protein Design at the University of Copenhagen (NNF25SA0105927), Independent Research Fund Denmark 3105-00232B and Carlsberg Foundation, grant CF25-1730. The work is funded by a grant from the Danish National Research Foundation awarded to the Center for Proteins in Memory (PROMEMO) (DNRF133) and the Lundbeck Foundation to M.K. (R480-2024-1163) and V.L. (R483-2024-1763). We thank Kasper Harpsøe for maintenance of the data and computing facility, ILF, KU. We thank Kasper Munch for valuable input on random forest classifier and Rune Kidmose for implementing protein design pipelines and maintaining computational infrastructure.

## Notes

### Competing Interest Statement

The authors have declared no competing interest.

