## Supplementary information for "Bindability of intrinsically disordered regions probed by *de novo* binder design"

* Equal contribution
** To whom correspondence should be addressed: M.K.: magnus@mbg.au.dk, J.M.R.: joseph.rogers@sund.ku.dk

Index:

### Supplementary Figures:



**Fig. S1:** Comparison of peptide:binder complexes to pdb equivalents and prediction sensitivity to IDR extension and AF version

**Fig. S2:** Preparation and validation of materials used for BTN-PUMA-CTD: PCB1 affinity determination

**Fig. S3:** Extended analyses of AlphaFold confidence metrics for disorder-extended ALFA-tag

**Fig. S4:** Biasing target peptides towards a secondary structure yields more hits in IDR tiling of GluN2B C-terminus

**Fig. S5:** Dependence of accuracy, precision, and recall on the number of trees used for the Random Forest Classifier.



### Supplementary Materials and Methods



- Expression of PCB1
- Synthesis of biotinylated PUMA-CTD
- BioLayer Interferometry

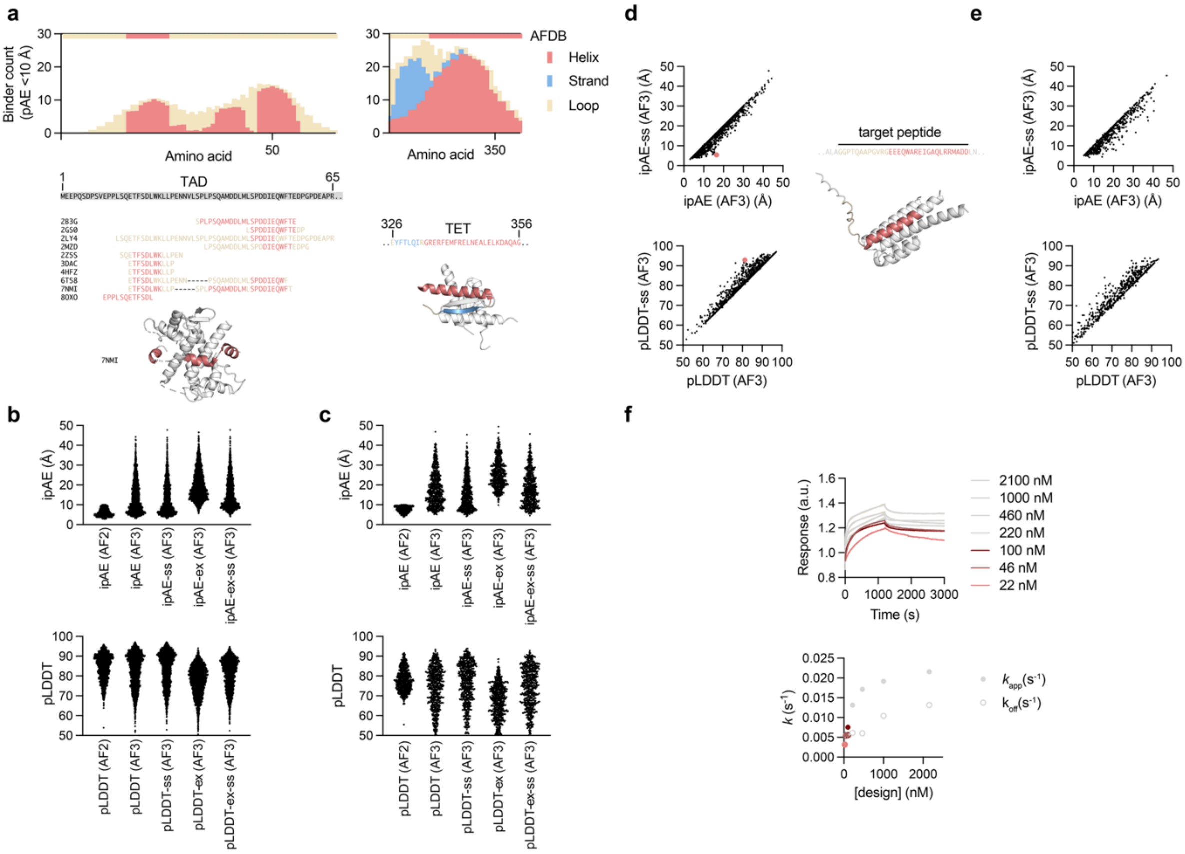


**Figure S1. Comparison of peptide:binder complexes to pdb equivalents and prediction sensitivity to IDR extension and AF version a)** PDB structure for p53 IDRs bound to other proteins, or involved in homo-oligomerization, have similar secondary structures to the p53 peptide in complex with designed proteins. **b)** For PUMA binders with AF2 ipAE < 10 Å (and RMSD <1 Å, binder aligned, relative to MPNNsol output structure), AF3 ipAE and pLDDT scores are improved when only aa within the original target peptide are used (i.e not the extended “-ex”), or aa that have secondary structure (helix or strand) in the predicted complex (“-ss”). **c)** Similar improvement for AF3 scores for p53, when taking the same subsets of aa. **d)** For PUMA when only including aa in the design peptide in AF3 scoring and aa that form secondary structure, the scores for some designs are improved, notably when the target peptide was incompletely bound in the complex. **e)** Similar results for p53. **f)** Individual BLI trances for **PCB1** binding to **BTN-PUMA-CTD**, fit to a single exponential decay, with linear drift to give apparent association rate constants $k_{app}$, and dissociation rate constants $k_{off}$. Traces in grey were excluded from the global fitting shown in Fig 2e.

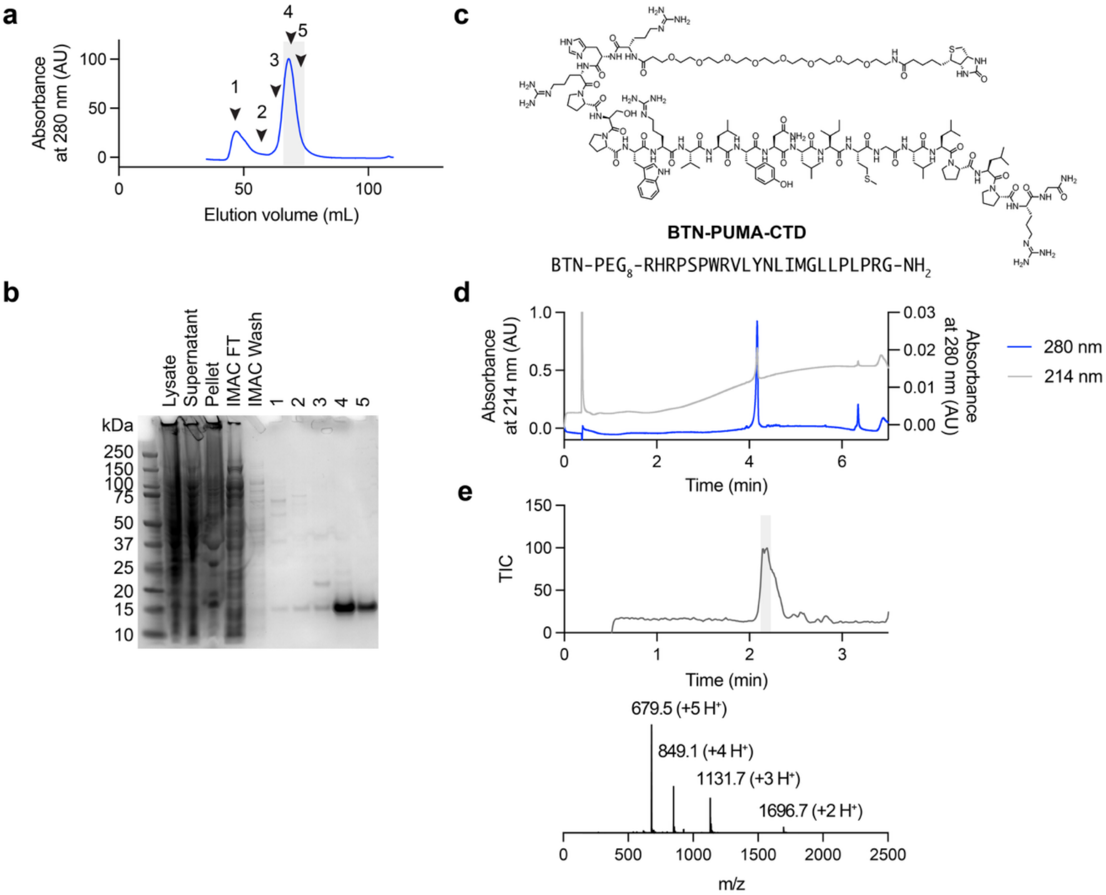



**Figure S2 Preparation and validation of materials used for BTN-PUMA-CTD: PCB1 affinity determination. a)** Size exclusion chromatography (SEC) for PCB1, region in grey pooled for further analysis. **b)** Denaturing SDS-PAGE for E.coli expression of PCB1, (FT = flowthrough), including SEC samples from fractions 1-5, with PCB1 band at the expected $M_r$ 15,243. **c)** Chemical structure of BTN-PUMA-CTD. **d)** UPLC trace showing BTN-PUMA-CTD elution as a single peak. **e)** LCMS analysis of BTN-PUMA-CTD. Mass spectra show for the highlighted region of the Ion Chromatogram (TIC) gave measured mass of 3392.0, consistent with the calculated exact mass of 3388.9, and Mr 3391.2.

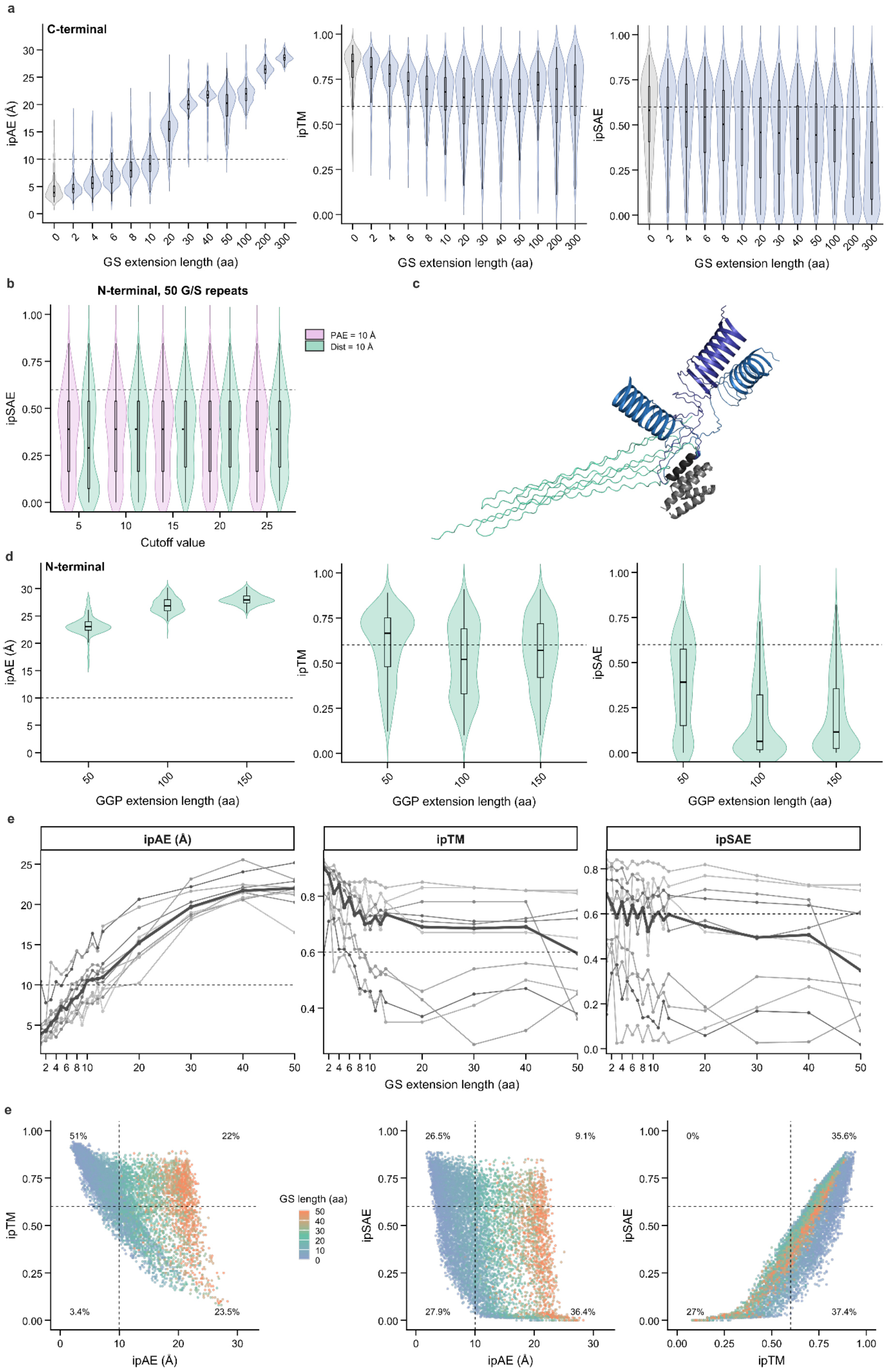



**Figure S3. Extended analyses of AlphaFold confidence metrics for disorder-extended ALFA-tag. a)** Effect of C-terminal G/S extensions of increasing length on AlphaFold confidence metrics. **b)** Distribution of ipSAE values for minibinders targeting the N-terminally modified ALFA-tag containing a 50-residue G/S extension while varying either the PAE cutoff or the distance cutoff, with the other parameter fixed at 10 Å. **c)** AlphaFold3 predictions of a minibinders (grey) binding ALFA-tag (black) with GS repeat extensions of 100 (blue antiparallel “beta tube”) or 150 (two cyan parallel “beta tubes”) amino acid residues in both termini. The prediction of extensions of 150 GGP repeats in each terminus is shown in green. AlphaFold3 predicts the unnatural secondary structures of the extensions with low confidence (plDDT<70) **d)** Comparison of ipAE, ipTM, and ipSAE for the N-terminally modified ALFA-tag with GGP extensions of increasing length (PAE cutoff = 10 Å; distance cutoff = 10 Å). **e)** Representative trajectories of AlphaFold confidence metrics across increasing extension lengths for 10 selected binders. **f)** Pairwise correlations among AlphaFold confidence metrics across extension lengths. Dots are colored according to G/S extension length.

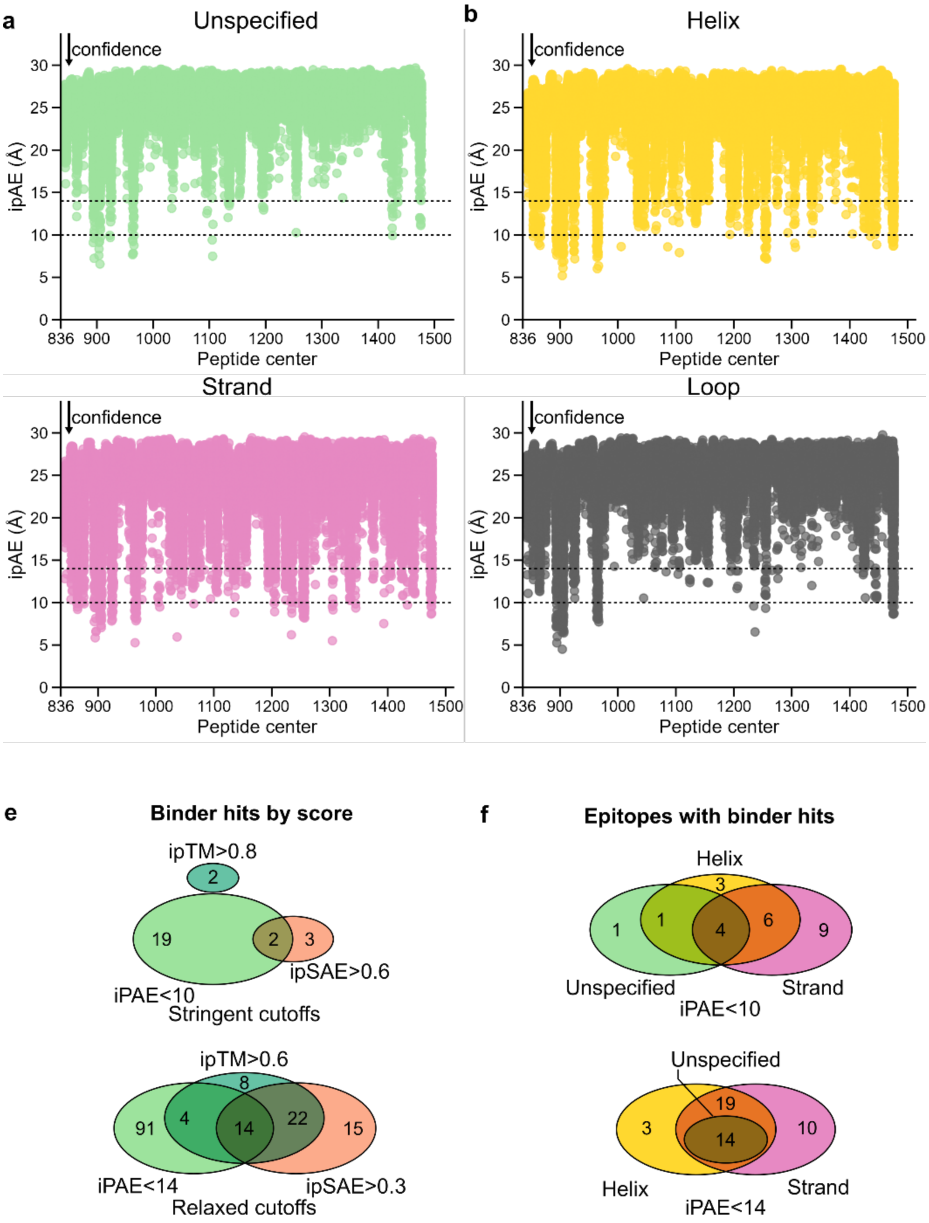



**Figure S4. Biasing target peptides towards a secondary structure yields more hits in IDR tiling of GluN2B C-terminus.** The ipAE scores of all designs vs. the center of the target peptide when the target secondary structure is unbiased **(a)** or biased towards helix **(b)**, strand **(c)**, or loop **(d)**. Stringent and relaxed cutoffs are shown by dashed and dotted lines, respectively. With ipAE, the binding complex confidence goes up when the score goes down. **e)** The overlap of binder hits counted with stringent or relaxed cutoffs between ipAE, ipTM, and ipSAE scores. **f)** The overlap of epitopes with more than one binder hit between IDR tiling campaigns with no bias or bias towards helix or strand.

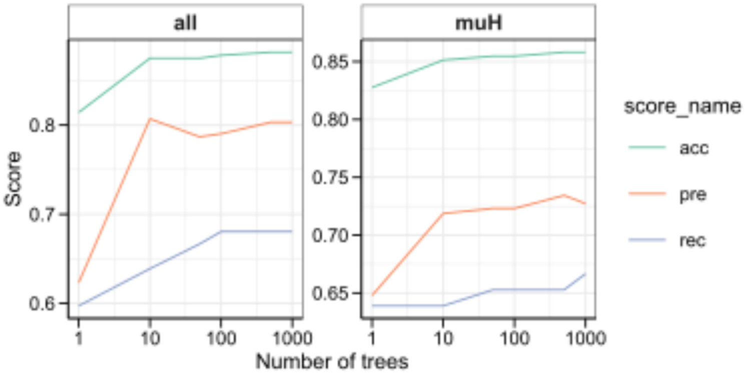


**Figure S5. Dependence of accuracy (acc), precision (pre), and recall (rec) on the number of trees used for the Random Forest Classifier.** The random forest classifier shown in main text figure 7 was trained with 1, 5, 10, 50, 100, 500, and 1000 trees to find the optimal number. 500 was chosen for the final model since accuracy did not improve when using 1000.

### Supplementary Materials and Methods

#### Expression of PCB1

PUMA CTD binder 1, PCB1, was chosen for its high AF3 pLDDT-ss score (averaging only aa that were helix or strand secondary structure, and part of the original design peptide) and low ipAE-ss. The target during design was the residues 163-178 of PUMA (HRPSPWRVLYNLIMGL)

With binder sequence of:

EKKQKEAIIEEYRSKLLKLIEEFVRNAGEMIRRALGLSRGTVEREERKIYEDFKVNFEENVVKSLLEKNLSLEEIKKIL
EKLYRESEEKLKEGEKLIKQILEG

E. coli optimized coding region was synthesized (gblock, IDT) and inserted into a custom pET28 vector using Golden Gate Assembly (NEB), for a final coding region of: His8, PreScission cleavage site, GS-linker, binder sequence, ‘GGW’ to add a Tryptophan for concentration determination, forming the final protein sequence PCB1:

MGSHHHHHHHHGSLEVLFQGPGSSEKKQKEAIIEEYRSKLLKLIEEFVRNAGEMIRRALGLSRGTVEREERKIYEDF
KVNFEENVVKSLLEKNLSLEEIKKILEKLYRESEEKLKEGEKLIKQILEGGGW

Plasmid was transformed into BL21(DE3), and a single colony was used to inoculate a LB starter culture supplemented with Kanamycin (30 ug/mL), before expression in autoinduction media (Overnight Express ™ Instant TB Medium, Novagen) supplemented with Kanamycin (30 ug/mL), incubated with shaking for 5 hours 37 °C, then 18 hours 18 °C. E.coli were pelleted by centrifugation, 6,000 g, 20 mins, 4 °C, and resuspended in 50 mM Tris pH 8.5, 500 mM NaCl, 10 % glycerol, 5 mM imidazole, 85 ug/mL Lysozyme from chicken egg white, 2 ug/mL DNase, and lysed using two passes through a cell disruptor (18 kpsi, 4 °C). Insoluble fraction was removed by centrifugation, 18,000 g, 45 mins, 4 °C, and the soluble fraction was loaded onto a gravity column with Ni-NTA agarose (HIS-Select, Millipore), washed with 50 mM Tris pH 8.0, 350 mM NaCl, 5 mM imidazole, 10% glycerol and eluted with 50 mM Tris pH 8.0, 350 mM NaCl, 350 mM imidazole, 10% glycerol, before size exclusion chromatography (Cytiva Superdex75 16/600) into 50 mM sodium, pH 7.0 before concentration, and concentration determination using absorbance at 280 nm and the predicted extinction coefficient (ProtParam, $\varepsilon = 9970\ M^{-1}\ cm^{-1}$).

#### Synthesis of biotinylated PUMA-CTD

Solid-phase peptide synthesis was conducted using a SYRO I peptide synthesizer. A peptide corresponding to PUMA 162-184 was synthesized in 25 µmol scale using Rink Amide AM resin (Matrix Innovation), coupled with 4 equivalents Fmoc-protected aa (Ambeed) in DMF/NMP, ~3.9 equivalents O-(1H-6-Chlorobenzotriazole-1-yl)-1,1,3,3-tetramethyluronium hexafluorophosphate (HCTU) (Ambeed) in DMF, 8 equivalents diisopropyl ethylamine (DIPEA) in NMP, at 55 °C for 15 mins. Fmoc-His(Boc)-OH was used to couple histidine. For Fmoc-Arg (Pbf) double coupling was performed. Fmoc-N-amido-$PEG_8$-OH (BroadPharm) was used to couple $PEG_8$. After each coupling, the resin is washed once with DMF. Fmoc deprotection was carried out with 40% piperidine in DMF 3 mins at room temperature, followed by 20% piperidine in DMF for 9 mins at room temperature, followed by three washes with DMF. Synthesis ended with 4 equivalents D-biotin, DIPEA, DIC plus 4.4 equivalents Oxyma to couple the N-terminal Biotin, 75 °C for 20 mins. The resin was washed three times in DMF, DCM, and dried before storage at -20 °C.

A cleavage cocktail of trifluoroacetic acid (TFA)/ triisopropyl silane (TIPS, Sigma-Aldrich)/1,2-Bis(2-mercaptoethoxy)ethane/3,6-Dioxa-1,8-octane-dithiol (DODT, Sigma-Aldrich) (92.5:2.5:2.5:2.5) was added to the resin-bound peptide and deprotection and cleavage from the resin was achieved by a 2x1 h incubation at room temperature while agitating, yielding the BTN-PUMA-CTD:

BTN-$PEG_8$-RHRPSPWRVLYNLIMGLLPLPRG-$NH_2$

The peptide was precipitated using ice-cold diethyl ether (VWR) and centrifuged at 4,000 g for 5 min at 4 °C. The pelleted peptide was washed one more time with ice-cold diethyl ether and centrifuged at 4,000 g for 5 min at 4 °C. The pelleted peptide was dissolved in H2O/MeCN (50:50), frozen and lyophilized.

The crude, lyophilized peptide was dissolved in DMSO and 0.22 um filtered. For peptide purification reverse-phase high-performance liquid chromatography (RP-HPLC) was applied using a linear gradient of 0.1 % formic acid (FA) in $H_2O$ and 0.1 % FA in MeCN. For the purification a C18 column (Agilent 5 Prep C18). Manual fractionation was performed according to the UV signal detection at 214 nm and mass spec. After combining suitable fractions, the peptides were frozen and lyophilized.

The purity of the collected fractions was determined at 214 nm with the use of an analytical reverse phase ultra-performance liquid chromatography (RP-UPLC) (Waters) system. A reverse phase C18 column was used, and the buffer system was comprised of $H_2O$:MeCN:TFA (solvent A: 95:5:0.1; solvent B: 5:95:0.1) at 0.45 mL/min. The collected fractions were also analyzed by electron spray ionization (ESI) liquid chromatography mass spectrometry (LC-MS) coupled to a triple quadrupole with a reverse phase C18 column (Zorbac Eclipse XBD-C18, 4.6 x 50 mm) using a binary buffer system consisting of $H_2O$:MeCN:formic acid (solvent A: 95:5:0.1; solvent B: 5:95:0.1) at 0.75 mL/min.

#### BioLayer Interferometry

BTN-PUMA-CTD was resuspended at 10 mM in DMSO, and diluted further in DMSO, then with 50 mM sodium phosphate pH 7.0, 0.005% Tween20, 0.5% DMSO, for a final concentration of 0.04 µM, and loaded on streptavidin tips using the Octet R8e BLI (Sartorius) to a signal of ~0.5 nm. After establishing a baseline in buffer 50 mM sodium phosphate pH 7.0, the tip was incubated with PCB1 in various concentrations in the same buffer, before inducing dissociation by transferring back to buffer.

Individual traces were fit to a single exponential decay with linear baseline drift. Only traces where association $k_{app}$ increased linearly with concentration of PCB1 (Fig. S1f), were used for global fitting using GraphPad PRISM (Fig. S2e), using:

```
Association = amp1*(1-exp(-(Kon*conc*1e-9+Koff)*X)) + start1
Dissociation = amp2*exp(-Koff*(X-TimeEndAsso)) + end2
Y=IF(X<TimeEndAsso, Association, Dissociation)
```
